# Whole-Genome Analysis Reveals Extensive Genetic Diversity and Distinct Genomic Signatures in Iranian Olive Cultivars

**DOI:** 10.64898/2026.12.26.776840

**Authors:** Matin Honarmand, Mohammad Hossein Pakdel, AliAkbar Asadi, Vahid Shariati, Mehdi Hosseini Mazinani

## Abstract

Iranian olive (*Olea europaea* L.) germplasm is a valuable genetic resource, but its genome-wide sequence variation remains poorly characterized. In the current study, we performed whole-genome sequencing of four major Iranian olive cultivars, Mari, Shengeh, Zard, and Dezful, to investigate genomic diversity and phylogenetic relationships. Following alignment to the reference genome (OLEA9), 28,947,887 filtered biallelic variants were retained, comprising 25,787,603 single-nucleotide variants (89.1%) and 3,160,284 indels (10.9%). From filtered biallelic variants, 8,543,585 sites confidently genotyped in all four cultivars which 3,064,318 (35.9%) were cultivar-specific. The Dezful cultivar, which is primarily cultivated in southwestern Iran, accounted for 58.0% of all strict private variants, displayed elevated private variant density across all 23 chromosomes, and showed lower pairwise similarity to the other cultivars, which are primarily cultivated in northern Iran. Consistently, a genome-wide SNP phylogeny of 22 olive accessions (comprising 18 publicly available) placed Mari, Shengeh, and Zard alongside previously sequenced Iranian accessions, whereas the Dezful cultivar branched separately near Mediterranean cultivars. These findings expand genomic resources for Iranian olive germplasm and provide a practical foundation for cultivar-specific marker development and breeding.

## 1. Introduction

The Iranian olives represent a highly valuable genetic resource for the world gene pool. It was shown that Iranian olives possess their own unique genetic background compared to the Mediterranean olive germplasm (Hosseini-Mazinani et al., 2014; Mousavi et al., 2017). Previous studies used molecular markers, such as SSRs, providing valuable insights into Iranian olive genetic relationships and variation. Studies on genetic differences of olives will be able to provide information about evolutionary processes in this plant and will help in understanding the genetic basis of economically significant traits in the species (Miho et al., 2021; Razeghi-Jahromi et al., 2022). Despite the known genetic diversity of the Iranian olives, their genomes have not yet been properly studied.

Whole-genome sequencing (WGS) offers a more comprehensive approach to characterize the olive genome structure and cultivar-specific differences. Development of genomic resources in *Olea europaea* has progressed considerably during the last ten years, starting from the release of the first widely recognized genome of the Spanish variety Farga in 2016, where an assembly of 1.31 Gb was achieved (Cruz et al., 2016). In 2017, the genome of the wild olive *Olea europaea* var. *sylvestris* was sequenced using the material collected in Turkey, creating another genome resource for the investigation of the olive genome and evolution of oil biosynthesis (Unver et al., 2017). Later, other efforts in this field expanded the representation of the cultivated olive germplasm and improved the genome assembly through improvements in sequencing technology. For instance, in 2020 the genome of the Spanish variety Picual was assembled using PacBio and Illumina sequencing, creating additional opportunities for the investigation of the genome evolution and domestication process in combination with the resequencing of the cultivated and wild accessions (Jiménez-Ruiz et al., 2020). In 2021, a chromosome-scale genome of the Spanish variety Arbequina was assembled, using Oxford Nanopore sequencing and Hi-C technology, allowing for the improvement of the assembly continuity (Rao et al., 2021). Later, in 2024, a gap-free and telomere-to-telomere genome of the Italian variety Leccino was assembled, improving genome continuity and resolution, and facilitating the study of genome organization and oil biosynthesis genes (Lv et al., 2024). Furthermore, in 2025 high-quality genomes of the Italian varieties Frantoio and Leccino were assembled using PacBio HiFi sequencing, allowing for the comparison of the structural variants of these cultivars (Sebastiani et al., 2025). In addition to these reference assemblies, large-scale whole-genome resequencing panels have characterized Mediterranean olive diversity (Jiménez-Ruiz et al., 2020; Julca et al., 2020; Bazakos et al., 2023). Iranian germplasm has remained severely underrepresented, with only two Iranian cultivars Mari and Fishomi, previously included in public whole-genome resequencing datasets (Jiménez-Ruiz et al., 2020). Before the current study, genetic diversity among Iranian olives were mostly studied using non-sequencing methods like SSRs and DNA barcoding with respect to internal transcribed spacer (ITS) and rbcL sequences (Hosseini-Mazinani et al., 2014; Mousavi et al., 2017; Firouzi et al., 2025).

Earlier marker studies provide essential context but do not resolve the genome-wide distribution of private and shared alleles. The recent high-throughput molecular and genomic studies have additionally shown the importance of genome-wide markers and reference assemblies for resolution of cultivar diversity and structural variation in olive (Gómez-Gálvez et al., 2024; Lv et al., 2024; Sebastiani et al., 2025). Thus, the current study presents, for the first time, the WGS of four major Iranian olive cultivars (Mari, Shengeh, Zard, and Dezful) to address specific questions that how much genome-wide single-nucleotide variants (SNVs) and indel variation is present across these cultivars and compare them with universal cultivars in the world. Genomic characterization of these four cultivars and generate hypotheses for future marker development and functional validation.

## 2. Materials and methods

### 2.1. Plant materials and DNA extraction

Four Iranian olive cultivars, Mari, Shengeh, Zard, and Dezful, have been chosen for whole genome sequencing (Figure 1). These cultivars have been selected because of their significance among other cultivars used commercially in various regions of Iran and are the most widely cultivated cultivars in terms of area of cultivation. Leaf samples were taken from adult trees grown in the Tarom Olive Germplasm Collection (Tarom Olive Research Station, Tarom city, Zanjan province). Genomic DNA was extracted from leaf tissue using a CTAB-based protocol suitable for tissues rich in polysaccharides and polyphenols (Porebski et al., 1997). DNA integrity was assessed by agarose gel electrophoresis 1%, and concentration and purity were assessed using a NanoDrop spectrophotometer.

**Figure 1.**
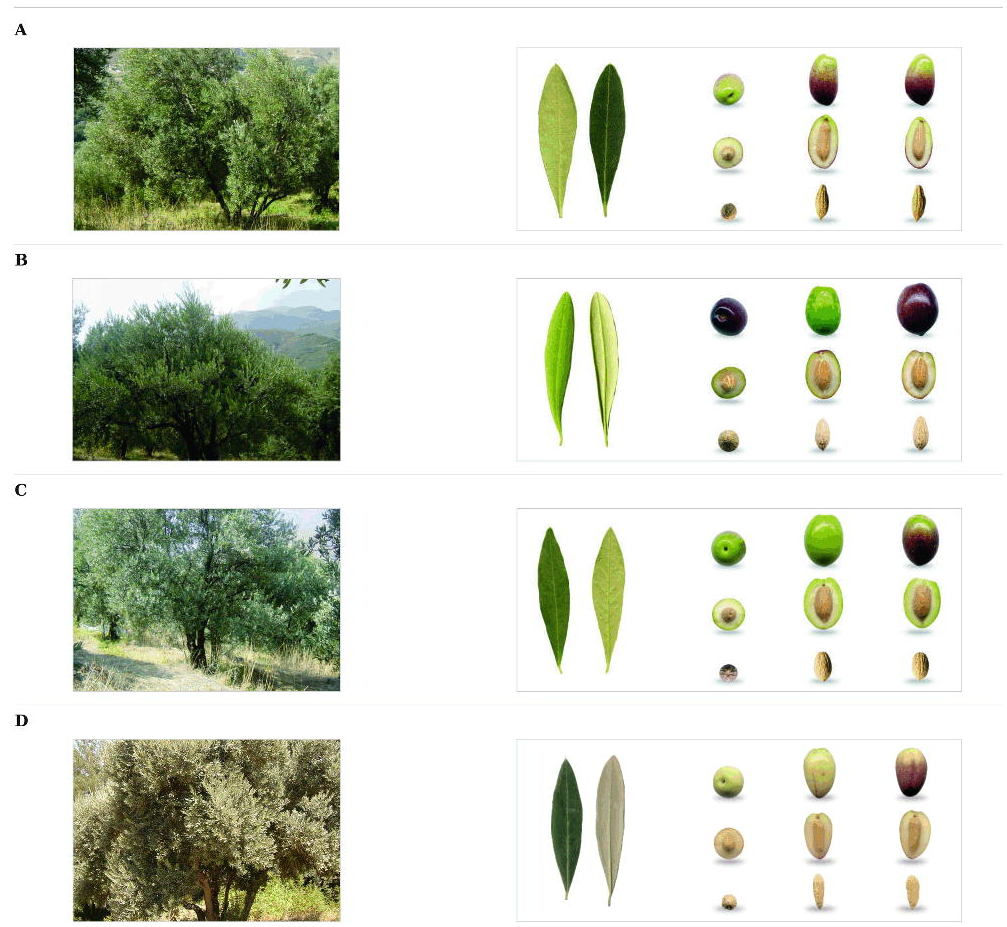
Tree habits (left) and leaf, fruit, cross-section, and endocarp morphology (right) of the four Iranian olive cultivars: (A) Mari, (B) Shengeh, (C) Zard, and (D) Dezful (Hosseini-Mazinani et al., 2013)

### 2.2. WGS and variant calling

Whole-genome sequencing of the selected cultivars was performed using the BGISEQ-500 platform in paired-end layout with a length of 150 nucleotides. Quality control of raw reads were performed using FastQC (v0.13.0) (http://www.bioinformatics.babraham.ac.uk/projects/fastqc/) and were trimmed by Trimmomatic (v0.39) to remove adapter sequences and low-quality bases (< 20) (Bolger et al., 2014). The clean reads were mapped to the *Olea europaea* ‘Farga’ reference genome (OLEA9) (Julca et al., 2020) using BWA-MEM (v0.7.17) (Li and Durbin, 2009). The resulting BAM files were sorted and indexed using SAMtools (v1.13) (Danecek et al., 2021). Variant calling was performed using GATK HaplotypeCaller (v4.2), followed by joint genotyping across the four cultivars (McKenna et al., 2010). The resulting joint variant dataset was annotated using the Ensembl Variant Effect Predictor (VEP; v110) against the OLEA9 reference assembly and Ensembl Plants release 57 gene models (McLaren et al., 2016; Julca et al., 2020). Variants were classified according to their genomic locations (intergenic, intronic, upstream, downstream, untranslated, and coding regions) and predicted impact levels (high, moderate, low, and modifier). Coding variants were further categorized into missense, synonymous, frameshift, in-frame insertion/deletion, stop-gained, stop-lost, and start-lost variants. Transition/transversion ratios were calculated for SNVs. Variant density was assessed across the 23 chromosomes using 1-Mb genomic windows.

### 2.3. Identification of shared and cultivar-specific variants

A cultivar was considered to carry a variant when its genotype contained at least one alternative allele. Variant sharing and cultivar-specific variants were assessed using two sets of criteria. In the strict set, only sites with confidently determined genotypes in all four cultivars were considered. A variant was classified as cultivar-specific when the alternative allele was present in one cultivar and the other three cultivars carried homozygous reference genotypes. In the lenient set, all sites were considered, and missing genotypes were treated as absence of the alternative allele. The lenient set was used exclusively to assess the potential inflation of private variant counts resulting from missing genotypes, whereas all reported results were based on the strict set unless otherwise specified.

Variants were categorized according to the number of cultivars carrying the alternative allele as private (present in one cultivar), shared by two cultivars, shared by three cultivars, or shared among all four cultivars. Gene-level sharing was assessed based on genes harboring confidently determined alternative genotypes associated with high- or moderate-impact variants. Genes were classified as shared or cultivar-specific according to the presence of these variants across the four cultivars, with strict private gene sets defined separately.

### 2.4. Pairwise genetic similarity

Pairwise genetic similarity among the four Iranian cultivars was estimated using the Jaccard index (*J*) based on confidently genotyped biallelic sites (DP ≥ 5 and GQ ≥ 20). For each cultivar pair, only sites with non-missing genotypes in both cultivars were retained. Genotypes were converted into binary presence/absence data, with a cultivar considered to carry the alternative allele if its genotype was heterozygous or homozygous alternative. The Jaccard index was calculated as the number of sites at which both cultivars carried the alternative allele divided by the total number of sites at which at least one of the two cultivars carried the alternative allele.

### 2.5. Phylogenetic analysis

A genome-wide SNP-based phylogeny was constructed using 22 olive accessions, comprising the four Iranian cultivars sequenced in the present study (Mari, Shengeh, Zard, and Dezful) and 18 publicly available cultivars retrieved from NCBI BioProjects PRJNA556567 (Jiménez-Ruiz et al., 2020), PRJEB35540 (Julca et al., 2020), and PRJNA782823 (Bazakos et al., 2023). The PRJNA556567 dataset included previously sequenced Iranian accessions labelled Mari and Fishomi, whereas the other datasets included Mediterranean cultivars and wild *Olea europaea* subsp. *sylvestris* accessions.

Raw sequencing reads from the 18 publicly available accessions were assessed using FastQC (v0.13.0) and trimmed using Trimmomatic (v0.39) (Bolger et al., 2014). The cleaned reads were mapped to the OLEA9 reference genome (Julca et al., 2020) using BWA-MEM (v0.7.17) (Li and Durbin, 2009), and PCR duplicates were marked and removed using Picard (v2.0.1). Variants were called for each sample using GATK HaplotypeCaller (v4.2) in GVCF mode (-ERC GVCF, with OverclippedReadFilter), followed by combining GVCFs using CombineGVCFs and joint genotyping using GenotypeGVCFs (McKenna et al., 2010). SNPs were subsequently filtered using GATK VariantFiltration to exclude sites with QD < 2.0, FS > 60.0, MQ < 40.0, MQRankSum < −12.5, or ReadPosRankSum < −8.0.

Filtered SNPs were processed using PLINK (v1.9) (Purcell et al., 2007) to retain biallelic SNPs with canonical nucleotide alleles, remove duplicate sites, and exclude loci with a missingness rate >5%, minor allele frequency (MAF) <5%, or deviation from Hardy–Weinberg equilibrium (P < 0.0001). Linkage disequilibrium pruning was performed using --indep-pairwise 200 20 0.1, corresponding to 200-SNP windows, a 20-SNP step, and an r² threshold of 0.1. Pruned genotypes were exported as allele counts and converted into a concatenated pseudo-alignment, with reference homozygotes encoded as A, alternative homozygotes as T, heterozygotes as W, and missing genotypes as N. Invariant sites were excluded, and a maximum-likelihood phylogenetic tree was inferred using IQ-TREE 3 (Wong et al., 2026) under the ascertainment-bias-corrected GTR+G+ASC model, with 1,000 ultrafast bootstrap replicates. The tree was rooted using the Moroccan wild oleaster accession Wild 07 (EU1, *O. europaea* subsp. *sylvestris*) and visualized using iTOL v6 (Letunic and Bork, 2024).

### 2.6. Functional annotation and enrichment analysis

Protein sequences were extracted from the OLEA9 genome, and the longest protein of each gene was annotated with the eggNOG-mapper web server (v3.0.0-beta6; DIAMOND search, e-value ≤ 0.001) (Cantalapiedra et al., 2021). GO terms were propagated to all their ancestor terms with the Bioconductor package GO.db (v3.20.0). Also, the identified variants were used for pathway enrichment analysis by local pipeline and in-house scripts.

### 2.7. Gene-family classification

Genes were classified from Pfam domains (Mistry et al., 2021) reported by eggNOG-mapper into LRR-RLKs, LRR-RLPs/other LRR proteins, S-domain/lectin RLKs, WAK/WAKLs, cysteine-rich RLKs, other kinases, NLRs (NB-ARC domain), cytochrome P450s, and UDP-glycosyltransferases. Among genes carrying at least one private high-, moderate-, or low-impact variant in a cultivar (or any variant in the combined panel), the probability of carrying a high-impact variant was modelled by binomial logistic regression adjusting for family membership, coding-sequence length, and variant count per gene. Odds ratios (OR) with 95% confidence intervals were computed, and p-values were Benjamini–Hochberg.

## 3. Results

Whole-genome sequencing of the four Iranian olive cultivars yielded 63.51 – 80.06 million raw reads per cultivar. Following quality filtering, 62.20 – 78.35 million clean reads were retained, corresponding to 10.66 – 13.30 Gb of sequencing data per cultivar. The clean reads exhibited mapping rates of 85.9 – 86.8% to the reference genome, with an estimated mean genome coverage ranging from 13.52× to 17.03× (Figure 2) (Supplementary file 1).

**Figure 2.**
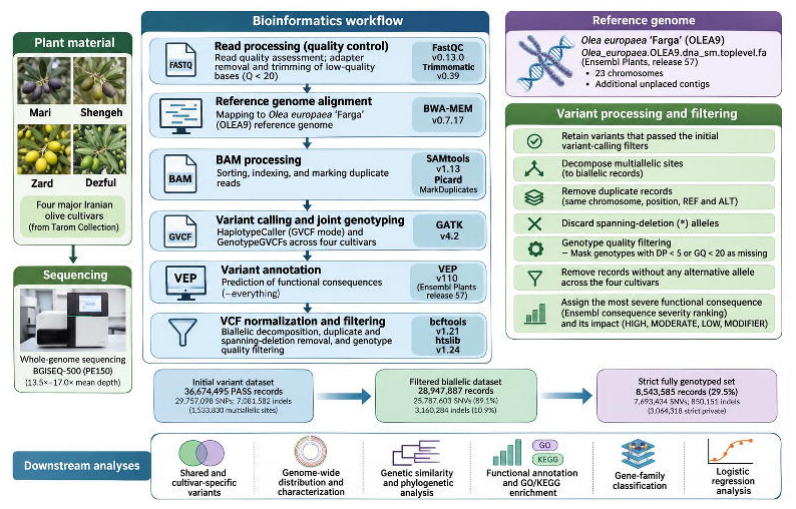
Overview and results of the whole-genome resequencing on the four Iranian olive cultivars

### 3.1. Genome-wide variant discovery

Joint variant calling across the four Iranian olive cultivars initially yielded 36,674,495 variant records passing primary site-level filters, including 29,757,098 SNP-containing records, 7,081,582 indel-containing records, and 1,533,830 multiallelic sites (Supplementary file 2). To generate a uniform biallelic dataset for downstream analyses, multiallelic sites were decomposed into biallelic records, duplicate variant keys and spanning-deletion alleles were removed, individual genotypes with read depth <5 or genotype quality <20 were masked as missing, and records without a retained alternative-allele carrier were excluded. After these filtering, 28,947,887 biallelic variant records were retained, comprising 25,787,603 SNVs (89.08%) and 3,160,284 indels (10.92%), partitioned into 1,703,318 deletions (5.88%) and 1,456,966 insertions (5.03%) (Supplementary file 2 and 3). Across individual cultivars, confidently genotyped filtered records ranged from 18,163,468 in Zard to 21,394,216 in Shengeh, with genotype missingness ranging from 26.1% in Shengeh to 37.3% in Zard (Supplementary file 4).

Across the complete filtered dataset of 28,947,887 biallelic records, Ensembl Variant Effect Predictor (VEP) annotation assigned the vast majority of variants to the modifier impact class (27,992,975 records; 96.70%), which predominantly comprises intergenic, intronic, upstream, and downstream variants. The remaining 954,912 records (3.30%) were assigned non-modifier predicted impacts, consisting of 476,629 moderate-impact (1.65%), 427,349 low-impact (1.48%), and 50,934 high-impact (0.18%) variants (Supplementary file 3). Although most genome-wide sequence variation resides outside protein-coding regions, predicted high- and moderate-impact variants represent key candidates for downstream functional analyses because they can alter amino acid sequences or protein structure; however, computational predictions do not by themselves establish phenotypic effects and require experimental validation.

To examine how specific predicted consequences were distributed among cultivar-specific alleles, we evaluated the most severe VEP consequence assigned to each variant in the strict private set 3,064,318 variants confidently genotyped across all four cultivars (Figure 3). Across every consequence category, Dezful carried the largest number of cultivar-specific variants, followed consistently by Shengeh, Zard, and Mari. Among coding consequences, missense variants were the most abundant (approximately 36,100 in Dezful, 12,100 in Shengeh, 8,320 in Zard, and 5,843 in Mari), followed by synonymous variants (approximately 27,000, 8,064, 5,537, and 3,740, respectively). Putatively protein-disrupting consequences occurred at much lower frequencies, with frameshift variants ranging from 536 in Mari to 2,047 in Dezful (939 in Shengeh and 751 in Zard) and stop-gained variants ranging from 251 in Mari to 1,078 in Dezful (412 in Shengeh and 302 in Zard). Among non-coding consequences, intergenic variants formed the largest class (approximately 894,300 in Dezful, 282,800 in Shengeh, 208,500 in Zard, and 164,800 in Mari), followed by upstream, downstream, and intronic variants. Together, these profiles confirm that the pronounced divergence of Dezful extends proportionally across both coding and non-coding consequence categories (Figure 3; Supplementary file 5).

**Figure 3.**
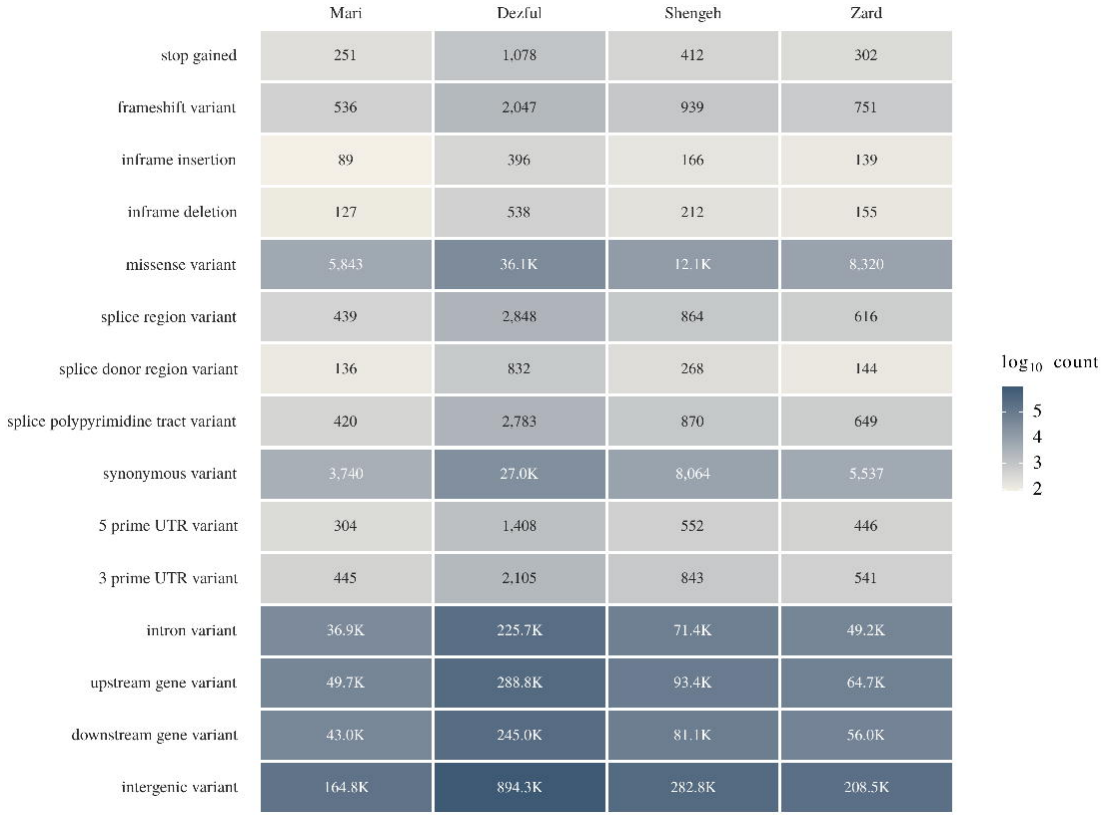
Distribution of predicted Ensembl Variant Effect Predictor (VEP) consequence categories among cultivar-specific (strict private) variants in Mari, Dezful, Shengeh, and Zard. Cell shading indicates log10 transformed variant counts.

### 3.2. Strict variant-sharing patterns

To characterize genomic variation shared among and specific to the four Iranian olive cultivars, the identified SNVs, insertions, and deletions (indels) were compared using an UpSet intersection plot. Among the filtered variant set, 8,543,585 biallelic sites (29.5%) were confidently genotyped across all four cultivars and were therefore used to assess alternative-allele sharing (Figure 4; Supplementary file 5). These sites comprised 90.0% SNVs, 5.4% deletions, and 4.5% insertions. Overall, 35.9% of the variants were cultivar-specific, whereas 17.9%, 19.0%, and 27.2% were shared by two, three, and all four cultivars, respectively.

**Figure 4.**
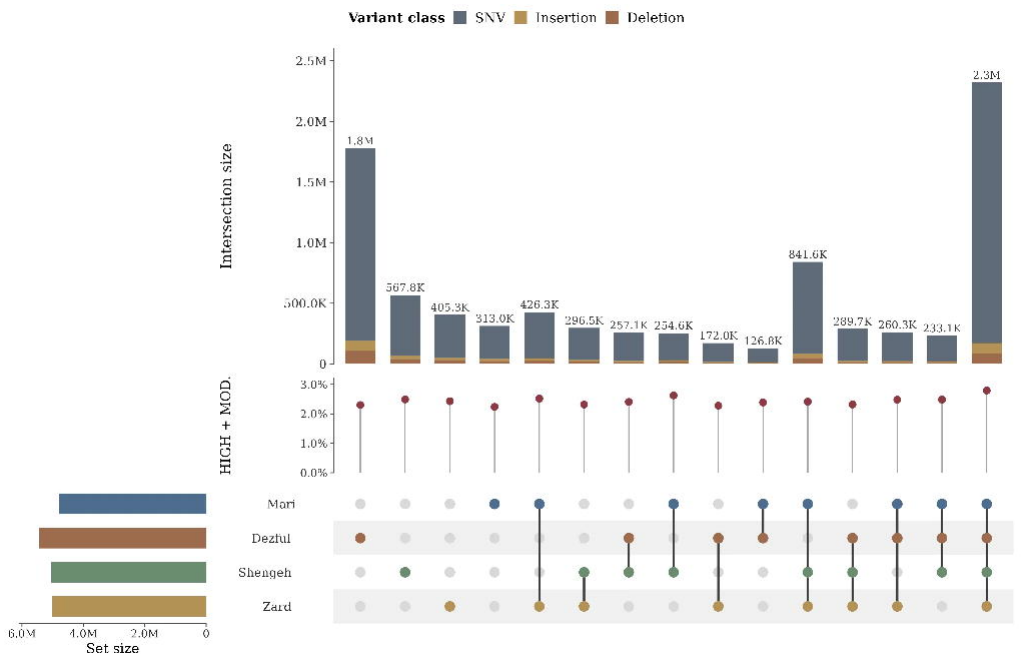
Strict variant sharing patterns among Mari, Shengeh, Zard, and Dezful.

Within this strict dataset, the total numbers of sites carrying an alternative allele were 5,438,461 in Dezful, 5,061,685 in Shengeh, 5,012,952 in Zard, and 4,776,909 in Mari compared with 14,397,884, 13,815,857, 11,482,710, and 11,875,614 alternative-allele sites, respectively, across the full filtered dataset (Supplementary file 4 and 5). Among the four cultivars, Dezful exhibited the highest number of cultivar-specific variants (1,778,251), followed by Shengeh (567,779), Zard (405,274), and Mari (313,014). Among pairwise intersections, the highest number of shared variants was observed between Mari and Zard (426,310), whereas the lowest was detected between Mari and Dezful (126,770). The largest three-cultivar intersection comprised 841,619 variants shared by Mari, Shengeh, and Zard, suggesting a greater degree of genetic similarity among these cultivars. Furthermore, 2,321,229 variants were shared across all four cultivars, representing a conserved component of their genomic variation. Nevertheless, the substantial number of cultivar-specific variants, particularly in Dezful, together with the variation in pairwise and higher-order intersections, highlights the considerable genomic diversity among the four Iranian olive cultivars.

### 3.3. Zygosity and chromosome-scale distribution

The zygosity analysis of cultivar-specific variants revealed a predominance of heterozygous variants across all four cultivars (Figure 5). Heterozygous variants accounted for 98.3%, 91.1%, 98.1%, and 97.7% of the private variants in Mari, Dezful, Shengeh, and Zard, respectively. In contrast, homozygous alternate variants represented a relatively small proportion of the private variant sets, with the highest proportion observed in Dezful (8.9%; 158,900 variants), followed by Zard (2.3%; 9,476 variants), Shengeh (1.9%; 11,000 variants), and Mari (1.7%; 5,229 variants). Consistent with these proportions, Dezful showed the largest number of heterozygous private variants (approximately 1.6 million), followed by Shengeh (556,700), Zard (395,800), and Mari (307,800). Furthermore, transition/transversion (Ts/Tv) ratios were highly comparable among the four cultivars, ranging from 1.88 in Zard to 1.93 in Dezful.

**Figure 5.**
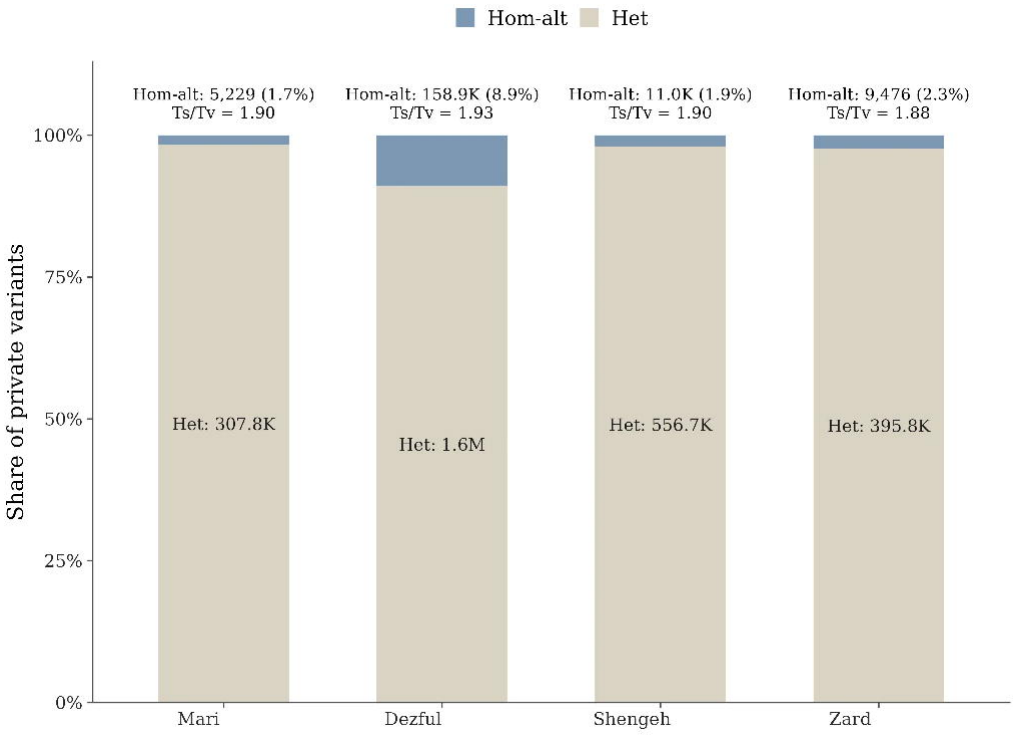
Zygosity distribution and transition/transversion (Ts/Tv) ratios of strict private variants.

Overall, these results indicate that cultivar-specific variation was predominantly heterozygous in all four cultivars, although Dezful exhibited a relatively higher proportion of homozygous alternate variants. The higher number of private variants in Dezful was not confined to a few genomic regions. Dezful generally had higher private variant density across all 23 chromosomes, with local maxima of up to about 6,700 private variants per Mb on chromosome 23 (Figure 6).

**Figure 6.**
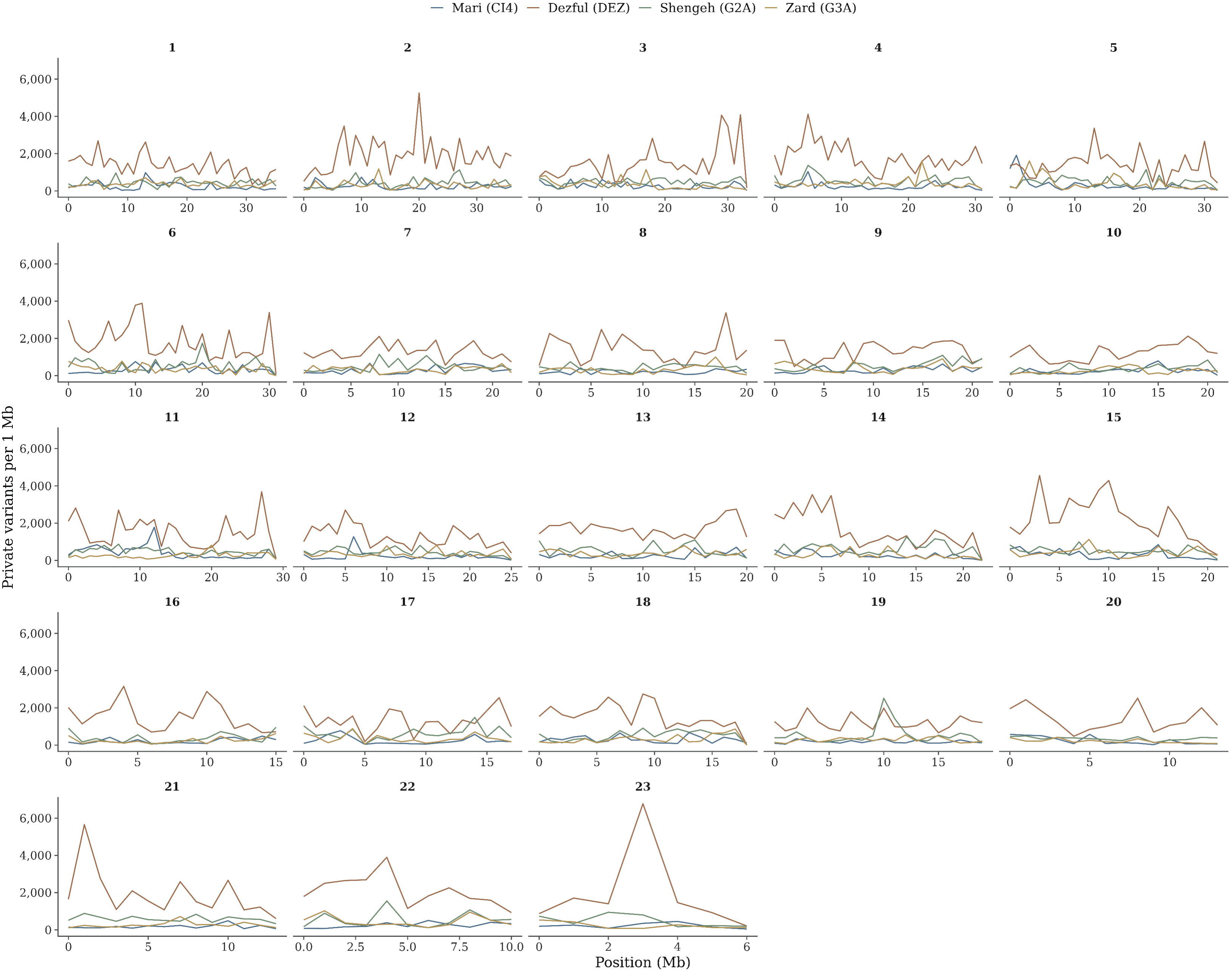
Chromosome-scale density of strict private variants in nonoverlapping 1-Mb windows along the 23 assembled olive chromosomes. Counts represent private biallelic variant records assigned to each window for each accession. Window counts are not normalized for callable bases or local mappability and should therefore be interpreted descriptively.

### 3.4. Genetic similarity and phylogenetic relationships

Pairwise Jaccard similarity results showed the sharing pattern grouped Mari, Shengeh and Zard together and set Dezful apart. Among variants shared by exactly two cultivars, the largest class was Mari–Zard (426,310), and the two smallest classes involved Dezful (Mari–Dezful, 126,770; Dezful– Zard, 172,015). Among variants shared by three cultivars, the Mari–Shengeh–Zard class (841,619) was about three times larger than any class including Dezful (233,094 to 289,718). Pairwise Jaccard indices were highest for Mari–Zard (0.628), Shengeh–Zard (0.566) and Mari–Shengeh (0.561), and lowest for the three pairs involving Dezful (0.378 to 0.390) (Figure 7; Supplementary file 6). The Ts/Tv ratio of SNVs was 1.88 to 1.93 for private variants of each cultivar and 2.05 for variants present in all four cultivars.

**Figure 7.**
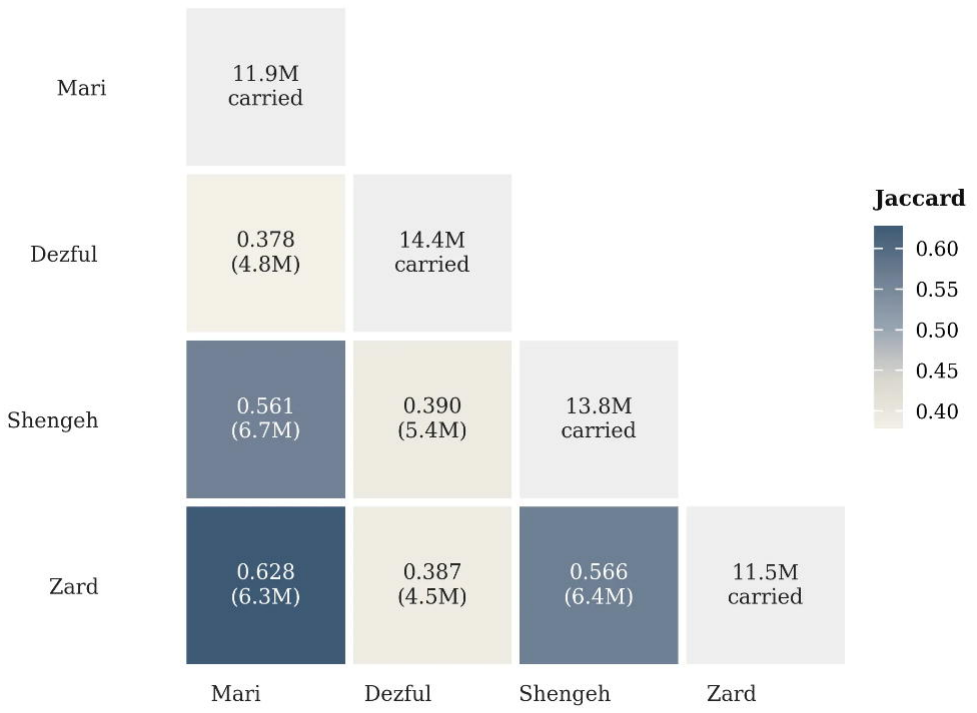
Pairwise Jaccard similarity matrix of alternative-allele profiles over sites confidently genotyped in both cultivars (shared ALT counts in brackets; total ALT-carrying sites on the diagonal).

The genome-wide SNP-based phylogenetic analysis included 22 olive accessions; the four Iranian cultivars in this study and 18 publicly available accessions (Figure 8; Supplementary file 7). The phylogenetic tree revealed that the three Iranian cultivars represent a single monophyletic group with two Iranian cultivars which were sequenced in a previous study, and one cultivar located in a different branch of the tree. Shengeh and Zard occupied neighboring positions in the phylogenetic tree, suggesting relatively close genetic relationships within the sampled accession panel. This observation was broadly consistent with the pairwise variant-sharing analysis, in which Shengeh and Zard exhibited a Jaccard similarity index of 0.566. However, the highest pairwise similarity among the four Iranian cultivars was observed between Mari and Zard (0.628), followed by Shengeh and Zard (0.566) and Mari and Shengeh (0.561). Thus, although the phylogenetic placement of Shengeh and Zard was compatible with their substantial genomic similarity, the pairwise comparisons indicated that the relationships among Mari, Shengeh and Zard were not fully represented by a single similarity ranking. Within the Iranian clade, the two Mari accessions sequenced in the present and previous study formed a tightly clustered sub-clade sister to Fishomi, Zard, and Shengeh, confirming their high genetic similarity as representatives of the same cultivar. It is important to notice that two distinct genotypes of the Mari cultivar which are sequenced in the current study and a previous study form a closely located and highly supported sub-clade, suggesting their high genetic similarity as two different variants or clones of the same cultivar. In contrast, Dezful occupied a different position from the other three Iranian cultivars and appeared near an accession labelled Arbequina. Its placement was consistent with the comparatively lower pairwise Jaccard similarity values observed between Dezful and the other Iranian cultivars (0.378–0.390). Dezful also carried the largest number of strict private variants among the four cultivars, with 1,778,251 variants representing 58.0% of the total private variants identified in the strict comparison. Together, these results indicate that Dezful exhibited a comparatively distinct genomic profile within the four-cultivar dataset, although the phylogenetic placement alone does not establish a specific evolutionary or geographical relationship with Arbequina. Additionally, the Dezful and Arbequina sub-clade is located inside a larger group, consisting of several Greece cultivars, including Amygdalolia, Mastoidis, and Koroneiki.

**Figure 8.**
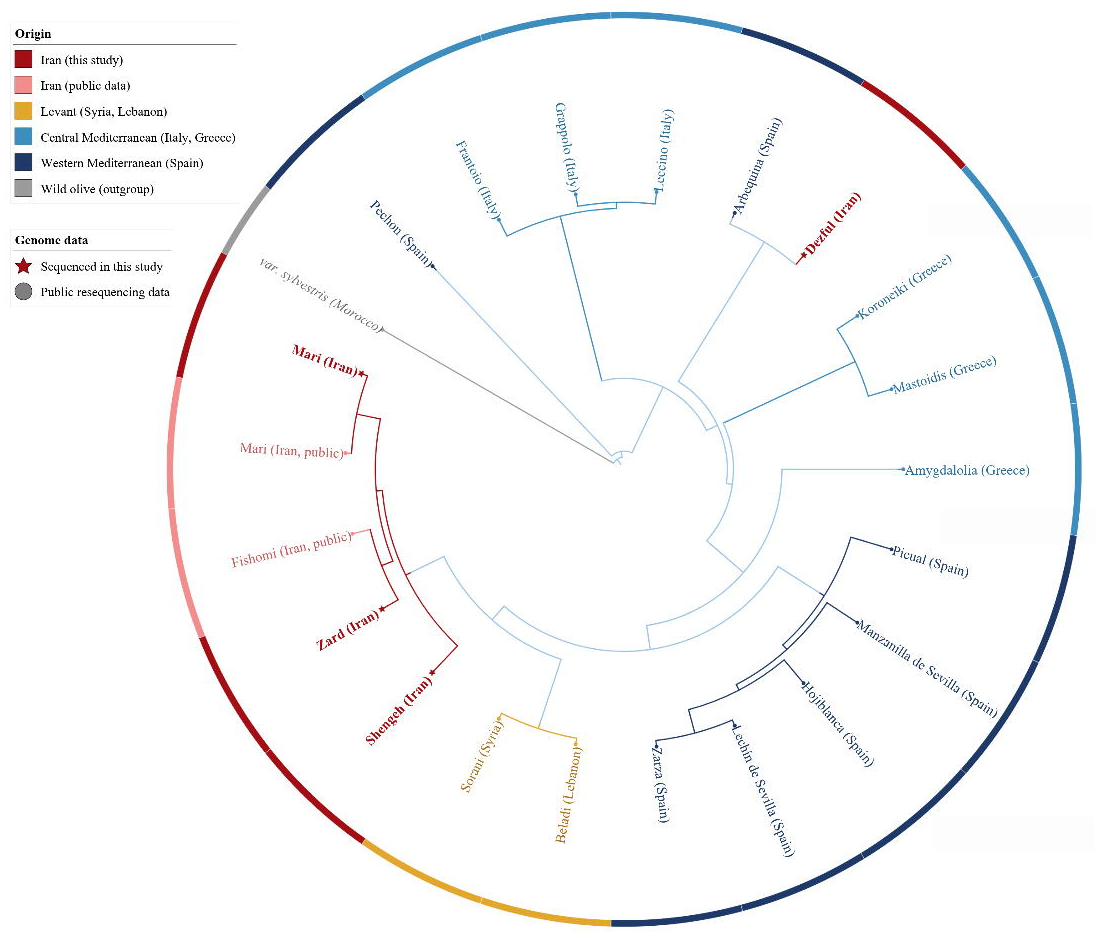
Maximum-likelihood phylogenetic tree based on genome-wide SNP data for 22 olive accessions, comprising the four Iranian cultivars sequenced in this study and 18 publicly available comparative accessions

In summary, the presented phylogenetic analysis highlights the genetic complexity of Iranian olive cultivars. As the Dezful cultivar belongs to the Mediterranean olive group along with the Arbequina variety, while the other three Iranian varieties belong to different sub-clades, it suggests that the cultivation of Iranian olives might be a result of separate introduction/domestication events in different parts of the Mediterranean basin.

### 3.5. Functional enrichment

Most variants in the strict set were predicted to have Modifier impact (95.4%), including variants located in intergenic, intronic, upstream, or downstream regions. Moderate-, low-, and high-impact variants accounted for 2.28%, 2.14%, and 0.22% of the total set, respectively, with 18,851 high-impact variants identified. Private variants showed a similar overall impact distribution (Figure 3; Supplementary file 5). Across cultivars, high- and moderate-impact variants together represented 2.2– 2.5% of private variants, although their numbers differed substantially. Dezful had the largest numbers of private high- and moderate-impact variants (3,843 and 37,080, respectively), followed by Shengeh (1,619 and 12,523), Zard (1,214 and 8,630), and Mari (932 and 6,072). Private variants predicted to introduce premature stop codons numbered 1,078 in Dezful, 412 in Shengeh, 302 in Zard, and 251 in Mari, while private frameshift variants numbered 2,047, 939, 751, and 536, respectively. At the gene level, 44,285 genes carried at least one high- or moderate-impact alternative allele in at least one cultivar. Of these, 24,381 (55.1%) were affected in all four cultivars, whereas 8,645, 5,557, and 5,702 genes carried such alleles in three, two, or only one cultivar, respectively. Among genes affected in a single cultivar, Dezful had the largest number (2,946), followed by Shengeh (1,328), Mari (736), and Zard (692). When considering strictly private variants, the numbers of genes carrying at least one private high- or moderate-impact variant were 14,558 in Dezful, 6,550 in Shengeh, 4,770 in Zard, and 3,557 in Mari; the corresponding numbers for private high-impact variants alone were 2,661, 1,179, 888, and 701, respectively (Supplementary file 8).

The distribution of predicted impact severity also varied according to the degree of variant sharing among cultivars (Supplementary file 9 and 10). The proportion of high-impact variants was greatest among private variants and those shared by two cultivars, and progressively declined among variants shared by three cultivars and those conserved across all four cultivars. Specifically, high-impact variants accounted for 0.248% of private variants and variants shared by two cultivars, 0.204% of variants shared by three cultivars, and 0.177% of core variants. When considering only high-, moderate-, and low-impact variants, the relative contribution of high-impact variants decreased from 5.96% among private variants to 5.66% and 4.52% among variants shared by two and three cultivars, respectively, and 3.22% among core variants. Conversely, the relative proportions of moderate- and low-impact variants increased with the number of cultivars sharing a variant. These patterns indicate that private variants were relatively enriched in predicted high-impact consequences compared with variants shared across all four cultivars.

Functional enrichment analysis of genes carrying predicted high-impact variants in the combined panel (18,804 genes) identified 157 plant-relevant GO terms (FDR < 0.05) grouped into 35 clusters, with fold-enrichment values of 1.21–2.62 (Supplementary file 11 and 12), including pathogen-associated molecular pattern (PAMP) receptor signalling, periclinal cell division, and Casparian strip assembly. At the cultivar level, genes carrying strict private high-impact variants showed significant enrichment in three cultivars (Supplementary file 13 and 12): Dezful (2,661 genes; 69 terms in eight clusters, fold enrichment 1.9–4.8, led by PAMP receptor signalling, detection of brassinosteroid stimulus, and Casparian strip assembly), Shengeh (1,179 genes; 15 terms in two clusters, fold enrichment 3.0–4.4), and Zard (888 genes; seven terms in two clusters, fold enrichment 3.5–4.9), whereas no enrichment was detected in Mari (701 genes). None of the terms enriched in the private high-impact sets of Dezful, Shengeh, and Zard was enriched in the corresponding synonymous (low-impact) control sets (Supplementary file 14). Among the combined high- and moderate-impact sets, no GO term remained interpretable after comparison with the low-impact controls; in Zard, the KEGG pathway flavone and flavonol biosynthesis was enriched (52 genes, mainly UDP-glycosyltransferases and cytochrome P450s; fold enrichment = 1.76, FDR = 0.004), although its borderline signal in the low-impact control (*P* = 0.052) warrants cautious interpretation.

### 3.6. Gene-family associations with high-impact variants

The recurring enriched GO terms primarily reflect cell-surface receptor kinases in *Arabidopsis*, while terms restricted to Brassicales (such as indole glucosinolate biosynthesis) reflect orthology-transferred labels of the underlying gene families rather than Brassicales-specific pathways in olive. Pfam domain classification of the genes behind enriched terms supported this pattern (Supplementary file 15 and 16): in Dezful, 92 of 235 genes were receptor-like kinases or LRR proteins (39 LRR-RLKs, 26 LRR-RLPs, 22 S-domain/lectin RLKs, 3 WAK/WAKLs, and 2 cysteine-rich RLKs) and 19 were cytochrome P450s; in Shengeh, 31 of 60 genes were receptor-like kinases/proteins and 12 were cytochrome P450s; and in Zard, 25 of 30 genes were LRR-RLKs or LRR-RLPs.

Adjusted logistic regression based on Pfam classifications confirmed significant associations between predicted high-impact variants and receptor- or resistance-related gene families (Supplementary file 17 and 18). In the combined panel, significantly elevated odds ratios were observed for NLRs (OR = 3.73, 95% CI 2.91–4.78, FDR = 1.42 × 10⁻²³), WAK/WAKLs (OR = 3.83, 95% CI 2.58–5.68, FDR = 3.53 × 10⁻¹⁰), S-domain/lectin RLKs (OR = 3.18, 95% CI 2.39–4.23, FDR = 3.55 × 10⁻¹⁴), LRR-RLPs/other LRR proteins (OR = 1.76, 95% CI 1.36–2.27, FDR = 9.35 × 10⁻⁵), and LRR-RLKs (OR = 1.63, 95% CI 1.32–2.00, FDR = 2.95 × 10⁻⁵).

## 4. Discussion

Whole-genome sequencing of Mari, Shengeh, Zard, and Dezful cultivars extends earlier molecular studies of Iranian olive germplasm from microsatellite and chloroplast markers to genome-wide sequence variation across coding and non-coding regions. Previous SSR surveys showed that Iranian cultivars and local ecotypes carry numerous private alleles and differ genetically from western Mediterranean collections (Hosseini-Mazinani et al., 2014; Mousavi et al., 2017). Analyzing 28,947,887 normalized biallelic variant records (25,787,603 SNVs and 3,160,284 indels) against the *Olea europaea* ‘Farga’ (OLEA9) assembly (Julca et al., 2020) provides a detailed view of shared and private alleles, chromosome-scale variation, and predicted gene-family impacts in these four cultivars.

A key technical point in this dataset is how strongly missing genotypes affect private variant counts at medium sequencing depth. Alignment to OLEA9 ranged from 85.9% to 86.8% at a mean depth of 13.52× to 17.03×, leaving 26.1% to 37.3% missing genotypes per cultivar after depth (DP >= 5) and genotype-quality (GQ >= 20) masking. Only 8,543,585 sites (29.5%) had confident genotypes in all four cultivars. When missing calls were treated as homozygous reference, apparent private variant counts increased 5.04-fold overall (from 3.06 million to 15.44 million, and up to 7.49-fold in Mari). Strict genotype-completeness filtering is therefore necessary before comparing private allele counts across samples, and direct comparisons with other olive datasets (Cruz et al., 2016; Unver et al., 2017; Jiménez-Ruiz et al., 2020; Julca et al., 2020; Mascagni et al., 2022; Bazakos et al., 2023) require matched reference assemblies, callable regions, and filtering criteria.

Among the four cultivars, Dezful was clearly separated from Mari, Shengeh, and Zard across every comparison. Dezful carried 1,778,251 strict private variants, representing 58.0% of all private variants and 3.1 to 5.7 times more than Shengeh, Zard, or Mari. It also had a higher proportion of homozygous-alternative private variants (8.9% vs. 1.7%–2.3%) and higher private variant density across all 23 chromosomes, with local peaks reaching about 6,700 private variants per Mb on chromosome 23. Pairwise Jaccard similarity showed the same split: values among the three northern cultivars ranged from 0.561 to 0.628 (highest between Mari and Zard), whereas every pair involving Dezful was lower (0.378–0.390). This contrast corresponds to the geographic separation between northern Iran and the warmer southern climate of Khuzestan, and is consistent with earlier marker studies showing multiple differentiated lineages within Iranian olive germplasm (Hosseini-Mazinani et al., 2014; Mousavi et al., 2017).

In the 22-accession phylogenetic tree, the four Iranian cultivars did not form a single monophyletic group. Mari clustered tightly with the previously sequenced Iranian Mari accession alongside Fishomi, Zard, and Shengeh, consistent with the Iranian germplasm sequenced by Jiménez-Ruiz et al. (2020). In contrast, Dezful branched separately near the Spanish cultivar Arbequina within a broader Mediterranean clade. Recurrent admixture and the historical movement of clonally propagated cultivars are well documented across the Mediterranean olive gene pool (Julca et al., 2020; Bazakos et al., 2023; Gómez-Gálvez et al., 2024). Because tree topology in a 22-accession panel can reflect uneven sampling and admixture rather than direct descent, the proximity of Dezful to Arbequina should be treated as a descriptive result that requires broader sampling and branch-support verification before drawing conclusions about shared ancestry or agronomic similarity.

Predicted variant consequences showed a consistent pattern of constraint against protein-disrupting changes. Although 95.4% of strict variants fell in the modifire class, the share of predicted high-impact variants among non-modifier sites decreased steadily from 5.96% in private variants to 3.22% in core variants shared by all four cultivars, while moderate- and low-impact shares increased. Over the same gradient, the SNV transition/transversion ratio increased from 1.88–1.93 in private variants to 2.05 in core variants. Although sharing across four accessions are not a population allele-frequency spectrum, the lower representation of disruptive variants in the core set are consistent with purifying selection, as reported in other olive genome studies (Unver et al., 2017; Julca et al., 2020). At the gene level, 24,381 of the 44,285 genes with high- or modrete-impact variants were affected in all four cultivars, though shared gene membership does not imply identical underlying alleles, which is relevant when comparing candidate genes or expression profiles between cultivars such as Mari and Shengeh (Asadi et al., 2024; Razeghi-Jahromi et al., 2022).

Length-adjusted GO enrichment and Pfam gene-family regression pointed to receptor and resistance-related gene families as primary sites of high-impact variation. After adjusting for coding-sequence length, variant count per gene, and synonymous (low-impact) controls, predicted high-impact variants were enriched in NLR genes (OR = 3.73, FDR = 1.42 × 10⁻²³) and several receptor-like kinase families, including WAK/WAKL (OR = 3.83), S-domain/lectin RLKs (OR = 3.18), LRR-RLPs (OR = 1.76), and LRR-RLKs (OR = 1.63). Several orthology-transferred GO terms (such as indole glucosinolate biosynthesis, which is restricted to Brassicales) reflect these underlying LRR-RLK, LRR-RLP, and cytochrome P450 families rather than Brassicales-specific pathways in olive. In plant genomes, NLR and RLK genes typically occur in tandem clusters subject to birth-and-death evolution, presence–absence variation, and host–pathogen selection, which commonly leads to higher rates of frameshift and stop-gained polymorphism among cultivars (Van de Weyer et al., 2019; Barragan and Weigel, 2021). Recent chromosome-scale and gap-free olive genome assemblies similarly report extensive structural and copy-number variation in multi-gene families (Rao et al., 2021; Lv et al., 2024; Sebastiani et al., 2025). The lack of significant GO enrichment in Mari is likely due to lower statistical power from its smaller private high-impact gene set (701 genes vs. 2,661 in Dezful) rather than an absence of functional variation.

Practically, the 3,064,318 strict private variants and 44,285 affected genes offer a useful resource for olive germplasm management and breeding in Iran. Private SNVs and indels located in uniquely mappable regions can be developed into KASP or targeted SNP assays for cultivar identification, nursery certification, and resolving mislabeled accessions. In addition, because olive oil composition and phenolic profiles depend on both cultivar genetics and environment (Miho et al., 2021; Razeghi-Jahromi et al., 2022), cultivar-specific coding variants in receptor, signaling, and secondary-metabolism genes (including the UDP-glycosyltransferase and cytochrome P450 candidates enriched in Zard) provide candidate loci for future association and expression studies.

Several limitations should be kept in mind when interpreting these results. Sampling a single tree per cultivar captures accession-level variation rather than population allele frequencies, genome-wide heterozygosity, or formal selection parameters. Medium sequencing depth (13.52×–17.03×) and mapping to a single Spanish reference (OLEA9) introduce reference bias and missing calls, so the strict dataset favors well-mapped regions and misses large structural variants or novel sequences absent from OLEA9. In addition, predicted HIGH-impact variants in multi-copy NLR and RLK clusters can be affected by paralogous read mapping and annotation artifacts and therefore require targeted experimental validation, while broader Mediterranean and Iranian sampling will be needed to further refine phylogenetic placement and branch resolution. Larger Iranian and Mediterranean panels, long-read assemblies, and multi-environment phenotypic data will be needed to link these variants directly to agronomic traits.

## 5. Conclusion

Whole-genome sequencing of Mari, Shengeh, Zard, and Dezful provides a comprehensive genome-wide catalogue of sequence variation across four major Iranian olive cultivars, encompassing 28.95 million filtered biallelic variants and 3.06 million strict cultivar-specific alleles. From a methodological perspective, our results demonstrate that strict genotype-completeness filtering is essential at medium sequencing depth (13.5×–17.0×), as treating missing genotypes as absence of alternative alleles inflates apparent private variant counts approximately fivefold. Across strict variant-sharing, chromosome-scale density, pairwise similarity, and 22-accession phylogenetic analyses, the southern cultivar Dezful consistently stands apart from the northern cultivars (Mari, Shengeh, and Zard), reflecting the pronounced geographic and genetic heterogeneity of Iranian olive germplasm. These resources expand genomic infrastructure for Iranian olive and establish a practical foundation for cultivar-specific marker development, germplasm authentication, and breeding, while guiding future population-scale resequencing, long-read pangenomic assemblies, and phenotype-linked functional studies.

## CRediT authorship contribution statement

M.H. carried out experiment and contributed to analysis and interpretation of data, and wrote the original draft and revised the manuscript. MH.P. contributed to analysis and interpretation of data, wrote the original draft, and revised the manuscript. AA.A. contributed to analysis and interpretation of data, wrote the original draft, revised the manuscript, and done final revision on the manuscript. V.S. and M.HM. conceived and designed the project, supervised and confirmed the data analysis, and revised and approved the final manuscript. All authors have read and approved the final manuscript.

## Data availability

The raw whole-genome sequencing reads have been deposited in the NCBI Sequence Read Archive (SRA) under BioProject accession PRJNA1542632.

## Acknowledgements

This work has been partially supported by a; the National Institute of Genetic Engineering and Biotechnology (NIGEB), project numbers 843, 960, b; the Centre for International Scientific Studies and Collaboration (CISSC), Ministry of Science, Research and Technology of Iran, project number 4030627. The authors express their sincere gratitude to the administrator ship of Agricultural-Jihad Organization of Zanjan for providing access to Olive Research Station of Tarom.

## Declaration of generative AI and AI-assisted technologies in the manuscript preparation process

During the preparation of this manuscript, the authors used ChatGPT (OpenAI; https://chatgpt.com) to assist improvement of academic English and readability. The AI tool was not used to generate primary sequencing data or to independently produce the experimental or computational results reported in this study. All scientific content, analytical procedures, numerical results, interpretations, and references were reviewed and verified by the authors. The authors take full responsibility for the accuracy, originality, scientific integrity, and final content of the manuscript.

## Appendix A. Supplementary data

Supplementary Table S1: Whole-genome sequencing quality control, mapping statistics, and microbial read rates for the four Iranian olive cultivars. (Supplementary file 1)

Supplementary Table S2: Variant counts before and after filtering. (Supplementary file 2)

Supplementary Table S3: Genome-wide variant sharing patterns (lenient set) and VEP functional impact summary across all 28,947,887 filtered biallelic variants. (Supplementary file 3)

Supplementary Table S4: Per-cultivar genotype summary and cultivar-specific variants. (Supplementary file 4)

Supplementary Table S5: Variant sharing patterns and VEP functional impact summary across the four Iranian olive cultivars (strict set). (Supplementary file 5)

Supplementary Table S6: Pairwise variant sharing between cultivars. (Supplementary file 6)

Supplementary Table S7: Metadata, BioProject/SRA accession numbers, mapping rates, and sequencing coverage for the 22 olive accessions in the phylogenetic analysis. (Supplementary file 7)

Supplementary Figure S1: Distribution and overlap of genes affected by HIGH- and MODERATE-impact variants across the four olive cultivars. (Supplementary file 8)

Supplementary Figure S2: Distribution of HIGH-, MODERATE-, and LOW-impact variants according to their sharing degree among the four cultivars. (Supplementary file 9)

Supplementary Table S8: Functional impact classes by sharing degree (strict set). (Supplementary file 10)

Supplementary Figure S3: Summary of significantly enriched GO terms and KEGG pathways across the analyzed gene sets. (Supplementary file 11)

Supplementary Table S9: GO terms and KEGG pathways enriched among genes with private variants. (Supplementary file 12)

Supplementary Figure S4: Cultivar-specific enrichment of Gene Ontology terms in biological process (A), molecular function (B), and cellular component (C) categories. (Supplementary file 13)

Supplementary Table S10: Terms enriched in private HIGH sets re-tested in the synonymous (LOW) control. (Supplementary file 14)

Supplementary Figure S5: Distribution of Pfam-defined gene families among genes associated with enriched functional terms. (Supplementary file 15)

Supplementary Table S11: Gene-family composition of genes underlying the enriched terms. (Supplementary file 16)

Supplementary Figure S6: Odds ratios and confidence intervals for the enrichment of selected gene families among genes carrying private HIGH-impact variants. (Supplementary file 17)

Supplementary Table S12: Gene families carrying private HIGH-impact variants (logistic regression). (Supplementary file 18)

